# Mild hypoxia profoundly affects marine fish growth and performance, highlighting underestimated impacts of ocean deoxygenation

**DOI:** 10.64898/2026.12.08.772176

**Authors:** Magnus H. Husen, Niels G. Andersen, Keith Brander, Kim Birnie-Gauvin, Casper Gundelund, Sune Riis Sørensen, Mikael van Deurs, Jane W. Behrens

## Abstract

Declining ocean oxygen concentration is a global concern, with profound consequences for marine ecosystems, constraining aerobic processes and reshaping species distributions. While severe oxygen deficiency is known to cause exclusion or mortality of aquatic organisms, impacts of more subtle but ecologically highly relevant decreases in aquatic oxygen remains largely unstudied. However, the magnitude and underlying drivers of oxygen deficits vary substantially among marine environments. Our experiments show that, despite abundant food, prolonged exposure to mild hypoxia (4-6 mg O_2_ L⁻¹) at oxygen levels commonly considered suitable for fish, suppressed appetite, growth, and aerobic performance of a key marine predator, the Baltic Sea cod. Cod partly compensated by increasing their blood oxygen carrying capacity, but these physiological adjustments are insufficient to prevent reduced performance. The negative effects of mild hypoxia on fish stocks, likely contributing to the collapse of the Baltic Sea cod stock, was overlooked until recently, with lessons for monitoring and management other fish stocks and marine ecosystems globally. Future impacts on fish biomass may be underestimated in any marine ecosystems where the extent of mildly hypoxic areas is increasing and is much greater than areas conventionally described as hypoxic (<2 mg O_2_ L⁻¹). Binary classifications (e.g. into hypoxic and non-hypoxic) risk obscuring the ecological consequences of non-lethal reductions in oxygen that impose significant physiological and behavioral constraints.

## Introduction

Oceanic concentrations of dissolved oxygen have declined by approximately 2% since the 1960s and are predicted to decline by an additional 1 to 7% by the year 2100. This is driven by warming-induced decline in oxygen solubility and reduced ventilation of the deep ocean, however with considerable regional variability (1–3). The consequences for marine ecosystems and fisheries may be severe, particularly in areas where global causes of oxygen decline are exacerbated by regional and local factors (3–6).

Areas with dissolved oxygen concentrations below 2 mg O_2_ L⁻¹ are conventionally described as hypoxic (5, 7, 8). Oxygen levels above this threshold may nevertheless reduce the amount of oxygen reaching body tissues of aquatic organisms and affect physiological processes. Oxygen depletion occurs naturally in the semi-enclosed, shallow Baltic Sea (mean depth 58 m), however rising sea surface temperatures, combined with increased nutrient loading over recent decades, have led to severe oxygen declines at rates not observed in other seas (9, 10). In fact, the area of the Baltic Sea with oxygen content below 2 mg O_2_ L⁻¹ has expanded by more than a factor 10 over the past 115 years with adverse impacts on ecosystem functioning and major fisheries (6, 9, 11, 12).

Atlantic cod (*Gadus morhua*) is a key species in the Baltic Sea. Increasing anthropogenic nutrient inputs to the Baltic basin throughout the 20^th^ century stimulated marine productivity and supported increasing catches of cod in the central and eastern Baltic Sea in 1970s and early 1980s. Subsequent extensive eutrophication and consequent decline in oxygen, accompanied by high fishing pressure and parasitic liver worm infection, are major contributors to the observed biomass decline of the Baltic cod by more than 90%, with maximum length decreasing from 70 to 50 cm, and a concomitant decrease in body condition (13–15). A comparable scenario has subsequently occurred for cod living in the western part of the Baltic Sea, likely caused by high fishing pressure combined with an increase in bottom water temperature, expansion of hypoxic areas during late summer/autumn, and changes in diet composition (16, 17). Identifying mechanisms by which oxygen decline affects biota is a necessary step to evaluate how much of the observed biomass change is attributable to various factors and in assessing possible options for management and mitigation. The processes affecting cod growth may be direct (e.g. metabolic and genetic) or indirect (e.g. food availability or environmental stress factor), yet the determining factors are still under debate (15, 18, 19).

Some studies suggest that food supply has declined, causing slower growth, and hence reduced biomass (18, 20). Lower oxygen levels may however suppress appetite independently of food availability, resulting in decreased feeding rates (19, 21, 22). The latter hypothesis, that low oxygen level acts as a “limiting factor" by reducing appetite, food intake and metabolism, entails general physiological and behavioral processes that can be tested experimentally, as these processes act independently of contingent local factors, such as prey abundance.

Cod can undertake short feeding excursions into hypoxic bottom waters but must return to well oxygenated water to digest and repay a potential oxygen debt (23–26). As the extent of low oxygen conditions increases, especially in warm summer and autumn months, finding optimal oxygen conditions may be challenging, as the fish must constantly trade-off predator avoidance against seeking prey and favorable environmental conditions (27).

Most studies of oxygen tolerance in fish have estimated critical oxygen levels to maintain aerobic energy production, or levels where loss of equilibrium occurs i.e. lethal low levels of oxygen (28) The limited information on potential effects of less severe reductions in oxygen on fitness-related performance traits comes from aquaculture studies, but such mild hypoxia has been largely ignored for wild fish (29, 30). This is despite the fact that subtle reductions in oxygen are increasingly prevalent in aquatic systems and thus arguably of great ecological relevance.

We investigated the physiological responses of Baltic cod to mild hypoxia (4–6 mg L⁻¹) in a controlled experimental environment with monitored *ad libitum* feeding. This level of mild hypoxia is rarely studied in relation to performance of fish but matches levels of oxygen that are likely to be prevalent in most semi-enclosed aquatic habitats, including the Baltic Sea. We tested the hypothesis that subtle, long-term (∼6 weeks) reductions in dissolved oxygen impair fitness-related traits related to feeding, growth and physiological performance.

Our aim is to provide knowledge which can be used to advance the ecosystem-based approach to fisheries management by estimating the magnitude of environmentally driven decrease in growth in populations models and thus evaluating effects on reference points and potential recovery period of Baltic cod. More generally, we aim to call attention to the risks of overlooking environmentally driven productivity changes in management and rebuilding strategies.

To support our case for the ecological relevance of mild hypoxia, we estimated the expanding extent of mild hypoxia in the Western Baltic Sea from 1993 to 2025 and thus evaluated whether mild hypoxia represents a recurring and increasing habitat constraint for western Baltic cod. Given that oxygen levels are declining globally, and that physiological responses to low oxygen are generic across species, with some species-specific variations, the present study is applicable to any hypoxia-prone aquatic environments worldwide.

## 2 Methods

### Sample collection and experimental setup

Cod (∼200) were caught in September 2024 using fyke nets at three locations near the entrance to Copenhagen harbor, Denmark (latitude: 55.733. longitude: 12.583). The fish were transported to the Fish Biology Experimental Facility Lyngby where they were kept in two holding tanks with air-saturated recirculated water (10.2±0.1 °C, 19.6 ppt), to acclimate for four weeks, with a diurnal light cycle of 12:12 h (light:dark) and a 30 min transitional dawn and dusk period. Daily husbandry included visual health inspection, water quality control (NH_4_^+^, NO_2_^−^ and NO_3_^−^, pH, salinity) and tank flushing. During the four weeks of acclimation, cod were fed freshly thawed sandeel (*Ammodytes marinus*) every third day, corresponding to approximately 1.5% of their estimated body mass.

Following the four weeks of acclimation, the cod were fasted for one week, and 108 fish of comparable sizes were selected, measured, weighed (**Table 1**), and tagged with passive integrated transponders (PIT-tags), while under anesthesia (MS-222). The fish were distributed evenly into six 1300-L cylindrical treatment tanks (i.e. n=18 in each tank) receiving the same water as the holding tanks (11.8±0.2 °C, 19.6 ppt). An experimental water temperature of 12 °C was selected to match the maximum metabolic scope and thereby optimize growth (31). To reduce air-water gas exchange and maintain stable dissolved oxygen levels in the tanks, the water surfaces were covered with transparent bubble foil. Three of the six tanks were connected to a communal mixing tank, fitted with an oxy-/deoxygenation cylinder, controlled and monitored by 1-channel oxygen analyzer (OX10000, Loligo Systems ApS, Viborg, Denmark), and OxyGuard® Pacific (OxyGuard® International A/S, Farum, Denmark). N_2_ gas was added to the mixing tank supplying the three tanks with mild hypoxic water, to reduce O_2_ saturation to the desired 51.2±3.7% O_2_ (4.9±0.4 mg L^-1^) level over a 7-day period. The triplicate Normoxia treatment tanks at 95.4±2.2% O_2_ (9.6±0.2 mg L^-1^) were set up in an identical manner, however with O_2_ instead of N_2_.

All procedures were carried out according to the animal welfare regulations of the Technical University of Denmark and EU directive 2010/63/EU and covered by the ethical permit 2024-15-0201-01754 from the Danish Animal Ethics Committee.

### Feeding and energy intake

The cod were fed to satiation using sandeel with a mean energy content (*E*_F_) of 6.2±0.4 kJ g^−1^, determined by standard proximate composition analysis (32). Daily feed intake *F* (kJ d^−1^) was reported, to record changes in energy intake over time.

To avoid initial overloading of the digestive system, the per capita mean sustained maximum feeding rate of well-fed fish *C*_max_ (kJ d^−1^) according to the results of (33) was used to determine the amount of food allotted to the fish for the first two days (Supplementary material). On day 1 of the experiment, the amount allotted to the fish corresponded to a feeding level *f* =25% of *C*_max_ and increasing to 50% on day 2. The fish were fed to satiation from day 3 onwards. Satiation was considered obtained when three consecutive sandeel hit the bottom of the basin and were ignored for more than 5 minutes (34).

The trials lasted for 42 and 44 days for Normoxia and mild Hypoxia treatments, respectively. Feeding ended one day before sampling to acquire the stomach contents from the fish that were not used for respirometry. All fish not used for respirometry were euthanized using an overdose of MS-222 (125 mg L^-1^ solution) to allow excision of physiologically relevant tissues and blood.

### Gastric evacuation rate and stomach filling

We examined the effects of mild hypoxia on gastric evacuation rate as well as on stomach content mass (stomach filling) each day immediately after feeding.

We recovered and weighed the stomach contents of the euthanized cod not used in the respirometry trials 24 hours after the last feeding (**Table 2**). The stomach filling *S_n_* (g) immediately after the last of the *n* feeding sessions was then estimated using a gastric evacuation model to hindcast the content from time of recovery to immediately after last feeding (35) (Supplementary material).

Also, the stomach filling *S_i_* on all days immediately after feeding were estimated as a result of the food mass remaining from the preceding day plus the consumption of the new meal (with an inter-feeding interval of 24 h) using the daily feeding rate *F_i_* and the evacuation model. Here, the value of *S_n_* emerges on the day of final feeding after successive calculations of *S*_i_ each day from start to end of the growth experiment.

The actual evacuation rate parameter was estimated iteratively to find the value that provides identical values of *S_n_* as estimated from two approaches described above. In the process, the evacuation rate parameter was expanded as a function of cod length, temperature, and feed energy density using the parameter values provided by (35) to estimate the feed-specific basic rate parameter ρ_0_. This allowed us to include cod length increase (by linear interpolation) during the growth experiment in the iterative process as well as to compare the estimates of the basic evacuation rate parameter ρ_0_ obtained from the two treatments.

The iterative process was executed on a group basis for each of the three replicates (basins) in the two treatments (**Table 2**), because we have data exclusively on the total daily feeding rate by basin.

### Body condition and specific growth rate

Body mass (*W*), total length (*L*) and body condition (K) of individual cod (n = 108) were determined before and after the experiment (**Table 1**) and used to calculate specific growth rate (*G*), assuming exponential growth of *W* (36).

Specific growth rate (*G*) was calculated as:

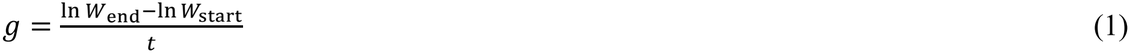

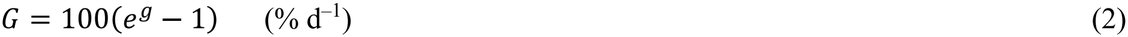

where *g* is the instantaneous growth rate assuming exponential growth of *W* (36). Stomach content at *t*=0 was expected to be 0 due to pre-treatment starvation (34). Additionally, gutted body weight and stomach content weight (*W*_sc_) were recorded at the end of the experiment.

**Table 1.** Morphometric data (mean ± s.d.) of Baltic cod from the start and end of the growth experiments at normoxia and mild hypoxia.

| Treatment | Start |  |  | End |  |  | *n* (†) |
|  | *W*<br>(g) | *L*<br>(cm) | *K*<br>(%) | *W*<br>(g) | *L*<br>(cm) | *K*<br>(%) |  |
|---|---|---|---|---|---|---|---|
| Normoxia | 187±48 | 28.3±2.0 | 0.82±0.11 | 402±99<sup>*</sup> | 32.7±2.5 | 1.13±0.11<sup>*</sup> | 54 (6) |
| Hypoxia | 196±52 | 28.8±2.2 | 0.80±0.08 | 328±75<sup>*</sup> | 31.8±2.3 | 1.00±0.09<sup>*</sup> | 54 (6) |

† Number of fish that died during the experiment. \* Indicate statistically significant differences between the mean values for the two treatments (*p* < 0.05). Full table is provided in **Table S1**, Supplementary material

The spleen, gonads and liver were extracted and weighed, to calculate gonadosomatic index (GSI), hepatosomatic index (HSI) and spleno-somatic index (SSI).

### Hematology

Blood samples were collected by caudal venipuncture immediately after euthanasia using heparinized 25G needles and 1ml syringes to transfer the blood to Eppendorf tubes. Blood hematocrit (Ht) measures erythrocyte content, as a percentage of total blood volume. Ht values were determined by the microhematocrit method, drawing blood from the Eppendorf tubes into capillary tubes, subsequently centrifuging the capillary tubes at 9,790×*g* for 2 minutes. To calculate Ht (%), the erythrocyte occupancy in length (mm) inside the capillary tubes was divided by the total blood “length” (37).

Blood hemoglobin concentration ([Hb]) was determined using the Hemocue Hb 801 system (HemoCue AB, Angelholm, Sweden), as grams of hemoglobin per dL of blood (38). 10 μL blood was drawn into a microcuvette and placed into the analyzer to obtain [Hb] in mmol Hb L^-1^, later to be converted to g Hb dL^-1^ using a conversion factor of 1.61.

### Aerobic performance

To study the effects of long-term exposure to mild hypoxia on aerobic performance, a sub-sample of n = 30 cod, (4-6 from each tank, ensuring n = 15 for each of the two treatments) were chosen for respirometry. The cod were selected so that they represented the entire weight range across both treatments. The selected individuals were fasted for 4-5 days to ensure a postabsorptive state that should maximize energy available for performance, by reducing confounding effects of specific dynamic action (SDA) (34, 39–41).

Intermittent flow-through respirometry was employed to measure the oxygen uptake rates (ṀO_2_, mg O_2_ kg⁻¹ h⁻¹) of individual fish at their respective acclimated oxygen saturation. Physiological performance was evaluated across three different metrics: minimum metabolic rate (MinṀO_2_), maximum metabolic rate (MMR), and aerobic scope (AS).

For each trial, up to four fish were run in parallel using static respirometers with a closed-circuit recirculation loop, placed in a 250-L tank supplied with a flow through of either oxygen-saturated water (normoxia treatment) or deoxygenated water (mild hypoxic treatment, ∼ 55% O_2_). Vertical black plates separated each respirometer to reduce fish disturbance, and a large curtain enclosed the setup to minimize external disturbances.

To obtain MMR, individual fish were chased intensively for 3 minutes in a 1300-L cylindrical tank, followed by 1 minute of air exposure. The fish was then placed promptly in a respirometer to measure oxygen consumption during five 90-second loops (flush = 1 s, wait = 1 s, and measure = 90 s) (42–44). Subsequently, MinṀO_2_ was determined in 12-min loops for 22-24h (f = 360 s, w = 60 s, and m = 300 s). Background respiration was measured as O_2_ reduction in the empty respirometry chambers after each MinṀO_2_ trial, across five 4-min loops (f = 60 s, w = 60 s and m = 120 s).

MMR was determined as the highest ṀO_2_ following the chase protocol, or from spontaneous activity during the subsequent MinṀO_2_ trial, if ṀO_2_ exceeded the measurements from the MMR protocol (this was the case for 19 individuals). MinṀO_2_ was selected instead of standard metabolic rate (SMR) as several fish never reached a prolonged resting state during the trials, preventing the reliable determination of SMR (43). MinṀO_2_ was calculated as the mean of the 10% lowest ṀO_2_ values after removing the 5 lowest measurements (43). All respirometry metrics were corrected for background respirometry. AS was calculated as the difference between the background corrected MinṀO_2_ and MMR values.

### Data analysis and statistics

Data analyses were performed in R (http://www.R-project.org/, R Core Team 2024). Variance homogeneity was assessed for all variables using Levene’s test. Variables lacking variance homogeneity were analyzed using Welch’s t-tests or Welch’s ANOVA, and Games-Howell *post hoc* test to compare normoxia and hypoxia treatment groups. Variance homogenic variables were analyzed using two-sample t-tests or one-way ANOVA, and Tukey’s Honest Significant Difference (HSD) *post hoc* test for pairwise comparisons between treatments.

Energy intake was analyzed over time using an Analysis of Covariance (ANCOVA) including main effects of day and treatment. Subsequently, a pairwise comparison for slopes and intercepts, excluding the first two feeding days, was conducted.

Mean morphometrics, hematological and aerobic performance results were transformed using standardized mean differences (*SMD*) as a summary statistic in meta-analyses.

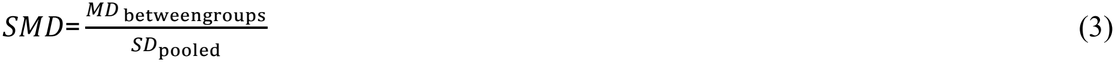

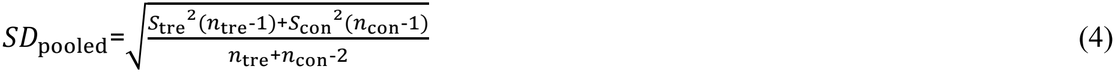

where *MD* is mean difference, *SD*_pooled_ is pooled sample standard deviation, *S*_tre_, S_con_, *n*_tre_ and *n*_con_ is the standard deviation and sample size of treatment and control groups, respectively (45).

### Spatiotemporal trends of hypoxia in inner Danish waters

Spatiotemporal trends of mild hypoxia were assessed within the geographical distribution of Baltic cod in inner Danish waters, using data from Copernicus marine service. Daily bottom-water oxygen concentrations were obtained from the Baltic Sea Biogeochemistry Reanalysis data (https://doi.org/10.48670/moi-00012) for the period 1 January 1993 to 31 December 2024 within four ICES sub-divisions, the Kattegat (3A21), the Belt Sea (3C22), the Sound (3B23), and the Arkona Basin (3D24) at a 2×2 km grid cell resolution.

To characterize spatiotemporal trends in mild hypoxia, the spatial extent and temporal persistence of mild hypoxia were quantified. Spatial extent was described as the daily fraction of the total number of grid cells which experienced mild hypoxia (<4.9 mg O₂ L⁻¹) each day from 1993 to 2024, and a rolling annual mean was calculated to highlight longer-term trends, for areas with a depth of ≥10 m. Temporal persistence was quantified for each grid cell as the longest continuous annual spell of mild hypoxia, defined as the maximum number of consecutive days within a year during which bottom-water oxygen remained below 4.9 mg O₂ L⁻¹, averaged across all years from 1993 to 2024.

To illustrate the spatial distribution of mild hypoxia during a documented period of poor oxygen conditions in early autumn 2024 (6–25 September 2024; (46)) the lowest bottom-oxygen concentration recorded for each grid cell during this period was used to classify it as being above or below 4.9 mg O₂ L⁻¹.

## 3 Results

### Energy intake

While energy intake was similar on Day 1, their trajectories diverged significantly over time. From Day 10, the normoxia group had significantly higher energy intake compared to the mild hypoxia group (p = 0.02), and they diverged further during the remaining period of the experiment. This trend was driven by a significant increase in energy intake over time for cod in normoxia, whereas cod in mild hypoxia showed a slightly decreasing trend (**Figure 1**).

**Figure 1.**
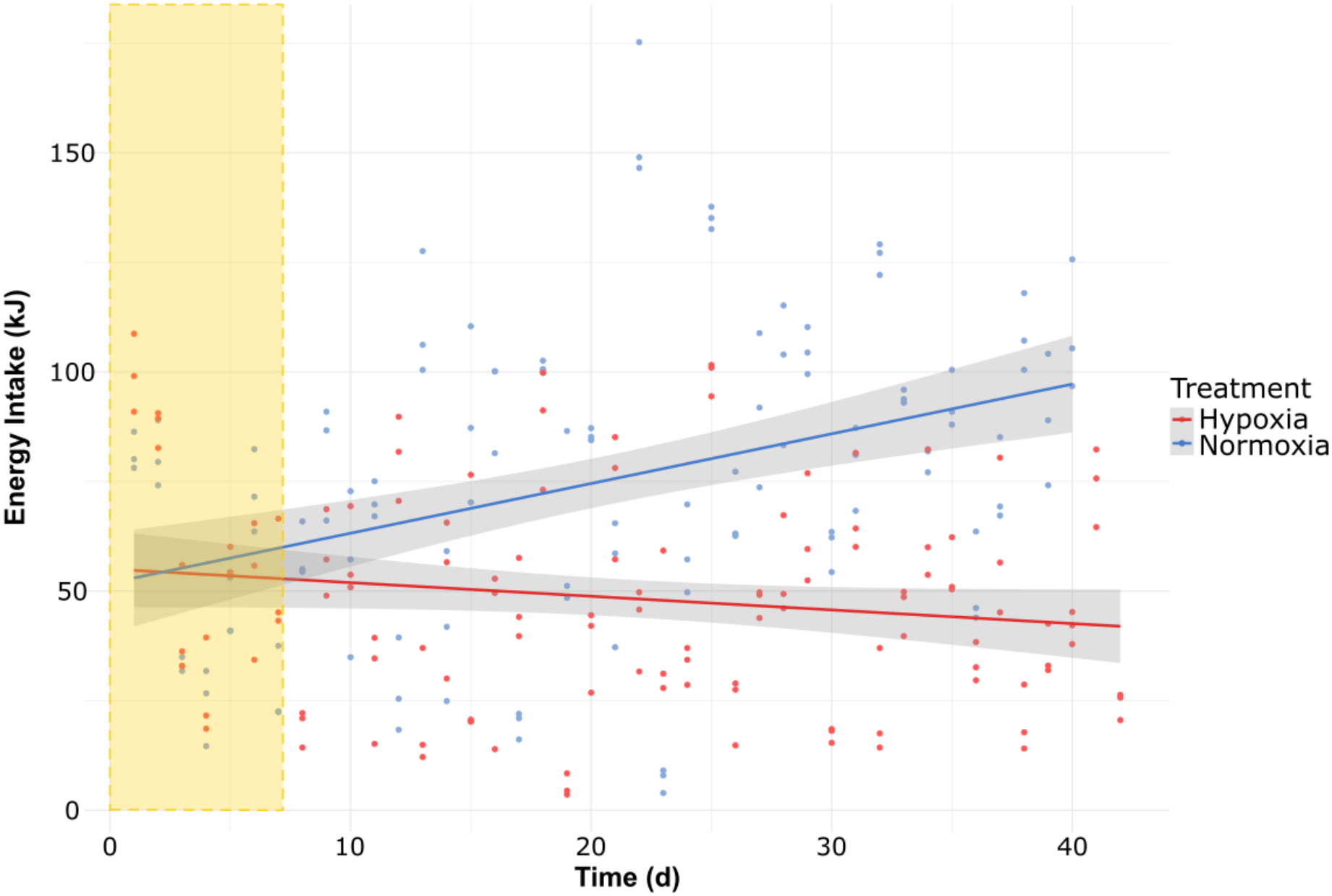
Average relationship between daily per capita food intake (kJ) and time (days) across the two treatments (mild hypoxia and normoxia). Individual data points are shown for each treatment group, along with linear regression trendlines and their 95% CI (shaded areas). Yellow shaded area shows the time of gradual oxygen decrease to the mild hypoxia level over 7 days.

### Gastric evacuation rates and stomach filling

The basic gastric evacuation rate parameter (ρ_0_) as well as the estimate of stomach filling immediately after last feeding (*Sₙ*) differed significantly between normoxia and mild hypoxia (**Table 2; full Table S2 in Supplementary material).** These differences demonstrate considerably reduced evacuation capacity and stomach filling in fish subjected to mild hypoxia (ρ_0_ by 41% and *S_n_* by 57%). Although the calculations of ρ_0_ only included the cod not used for respirometry, the calculations are assumed representative of the entire experimental population, which is corroborated by the low values of s.d. for the estimates of ρ_0_ within each treatment.

Initially, the estimated values of *S_n_* were higher for cod subjected to hypoxia in accordance with the lower evacuation rate. They decreased however over time of the experiment, probably in pace with acclimation of the fish to lower aerobic scope resulting in reduced appetite. In contrast, *S_n_* of the normoxia group showed an increasing trend as the fish grew in body size (**Figure S1** in Supplementary material).

**Table 2.** Gastric evacuation related data (mean ± s.d.) from termination of the growth experiments in normoxia and mild hypoxia at 12 °C and with a food energy density 6.2 kJ g^−1^. Evacuation times (*t)*, stomach content mass (*S_x_*) at its recovery, and basic evacuation rate parameter ρ_0_ are presented for each treatment along with sample size (n).

| Treatment | *t* | *S<sub>t</sub>* | †*S<sub>n</sub>* | †*ρ*<sub>0</sub> |
| Mean | (h) | (g) | (g) | × 10<sup>-3</sup> |
|---|---|---|---|---|
| Normoxia | 23.2 ± 2.9 | 3.90 ± 1.47 | 21.0 ± 2.1 | 4.16 ± 0.33 |
| Hypoxia | 23.8 ± 2.6 | 2.21 ± 0.86 | 9.0 ± 1.3 | 2.44 ± 0.12 |

### Morphometrics and growth

In alignment with our expectations, reduced oxygen and energy intake caused a significant limitation of *G* and the condition factor for the cod in mild hypoxia compared to those in normoxia (**Figure 2, full Table S1 in Supplementary material)**. While GSI was not impacted by the treatment, HSI and SSI were significantly lower under mild hypoxic conditions (**Figure 2)**. Increased liver indices at normoxia suggest increased energy intake, to build up a readily available lipid energy storage under more favorable conditions. Meanwhile, smaller spleens suggest a greater employment of stored erythrocytes under mild hypoxia.

**Figure 2.**
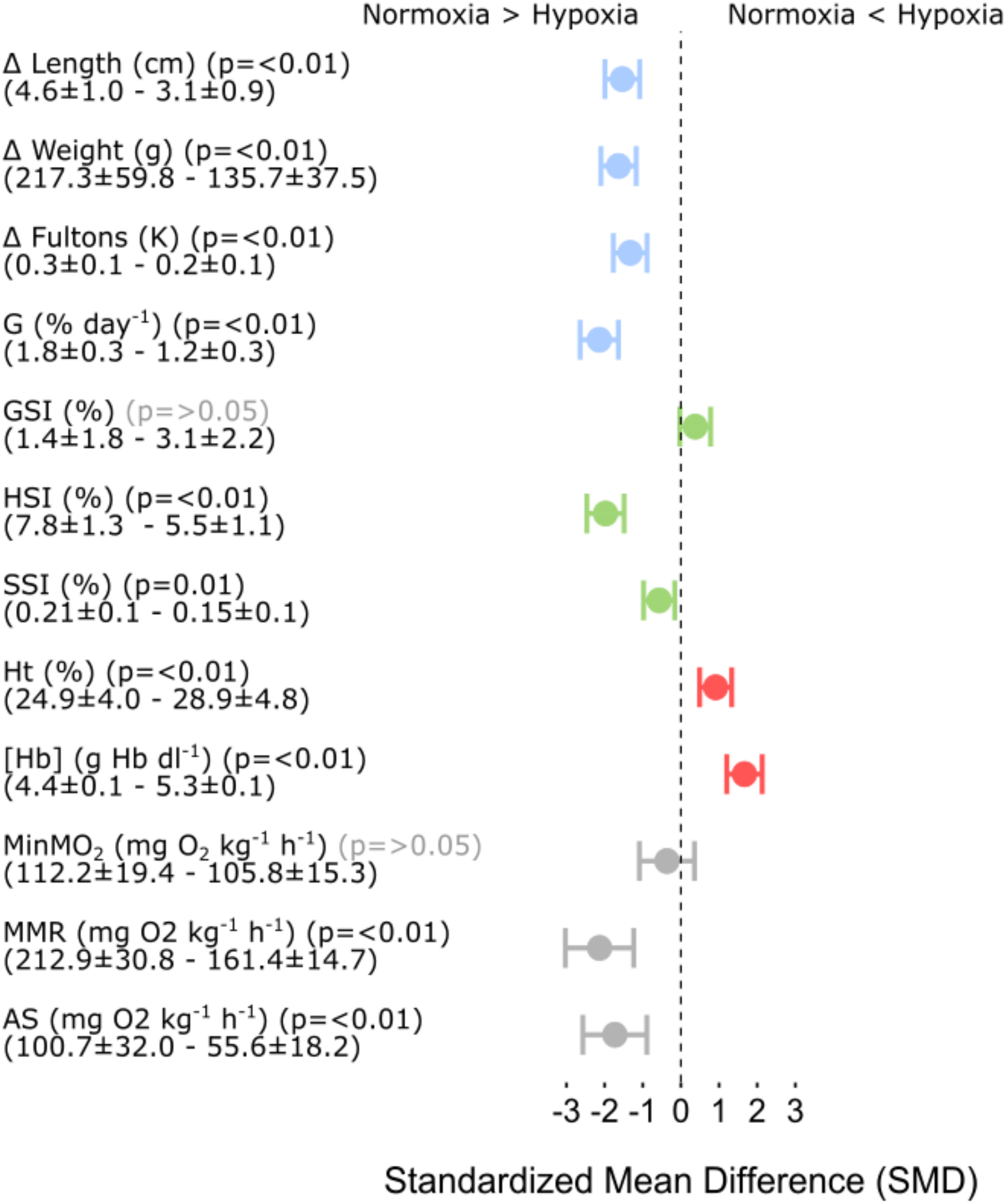
Treatment-specific effects of normoxia and mild hypoxia on Baltic cod. Positive or negative standardized mean differences (with 95% confidence intervals) that do not overlap zero show a significant difference between mean values of the two treatments. Change (Δ) in length, weight and Fulton’s condition index is the difference between start and end measurements, whereas specific growth rate (*G*), gonadosomatic index (GSI), hepatosomatic index (HSI), splenosomatic index (SSI), hematocrit (Ht) and Hemoglobin (Hb) are based on end measurements only. Minimum (MinṀO_2_) and maximum (MMR) oxygen consumption as well as aerobic scope (AS) were determined for selected individuals included in the respirometry trials only (see text for details).

### Hematology

To compensate for the lower oxygen availability and support an enhanced oxygen delivery capacity, mild hypoxia-treated cod significantly increased both hemoglobin concentration and hematocrit levels (**Figure 2)**.

### Aerobic performance

MinṀO_2_ showed no significant difference between the treatments, suggesting that the reported hematological plasticity was sufficient to maintain equivalent MinṀO_2_ under lower levels of dissolved oxygen. Conversely, long-term exposure to mild hypoxia significantly impaired MMR. The significantly decreased MMR led to a significant decrease in AS, indicating a suppressed capacity for aerobic performance and metabolic flexibility of cod under mild hypoxia (**Figure 2)**.

### Spatiotemporal trends of mild hypoxia in Western Baltic Sea

The daily fraction of grid cells experiencing mild hypoxia (<4.9 mg O₂ L⁻¹) showed a broadly stable pattern from 1993 to 2016, followed by a steady increase through to 2024 (**Figure 3**). Prior to 2016, daily hypoxic fractions exceeded 20% in only two years, whereas from 2016 onwards five years surpassed this threshold, with 2024 being the first year reaching 30%. The 365-day rolling mean reflects this shift, remaining relatively constant during the earlier period before rising markedly after 2016 (**Figure 3**).

**Figure 3.**
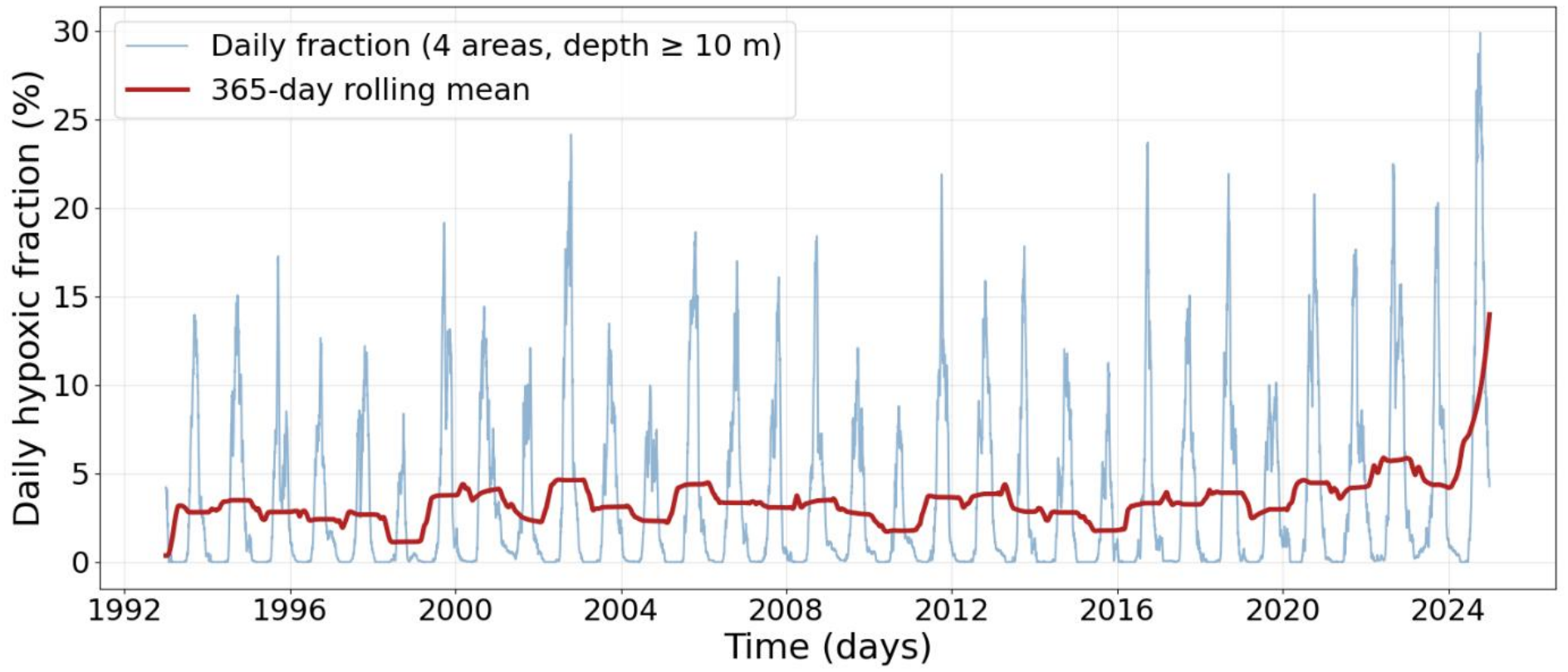
Daily fraction of the inner Danish waters affected by mild hypoxia from 1993 to 2024, calculated as the percentage of grid cells with bottom-water oxygen concentrations below 4.9 mg O₂ L⁻¹. The blue line shows the daily values and the red line shows the 365-day rolling mean, calculated for 1993–2024 using reanalysis dataset.

The spatial distribution of mild hypoxia during 6–25 September 2024 (**Figure 4A**) shows that approximately 41.5% of the analyzed area was classified as mildly hypoxic during this period, illustrating the spatial extent that mild hypoxia can reach during periods of poor oxygen conditions. The mean longest continuous hypoxic spell across the domain for the period 1993–2024 was 49 days (**Figure 4B**), reflecting the highly skewed spatial distribution of hypoxic persistence. Our analysis revealed that while 0.5% of the grid cells exceeded 100 days in mean longest spell, 13.0% exceeded 10 days. Supplementary analyses are provided in Supplementary material.

**Figure 4.**
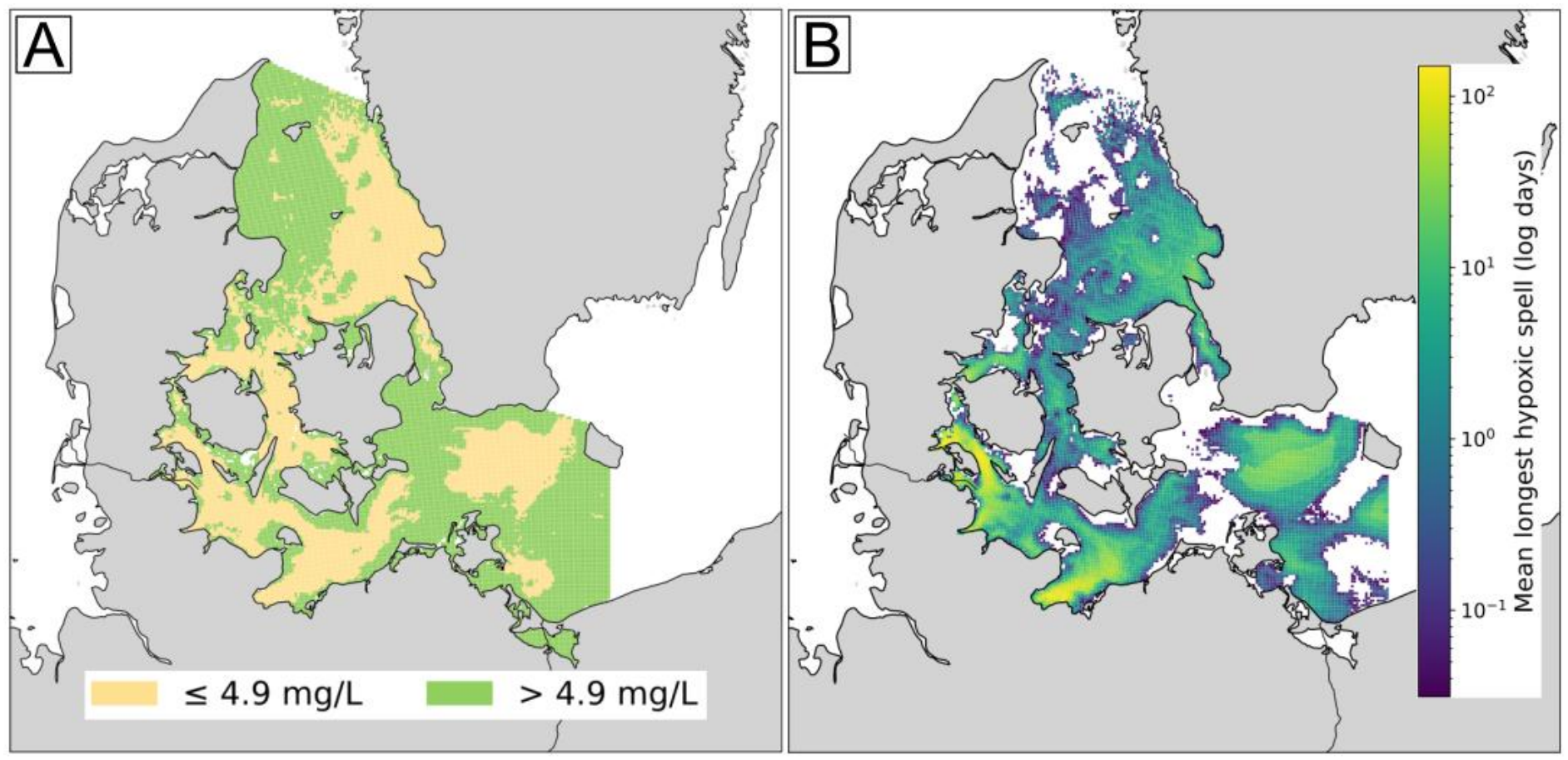
Spatial distribution of mild hypoxia in inner Danish waters, Western Baltic Sea. **A)** Presence/absence of mild hypoxia during 6–25 September 2024, based on the lowest bottom-water oxygen concentration recorded for each grid cell during this period. Yellow cells show mild hypoxic conditions (≤4.9 mg O₂ L⁻¹) and green cells conditions with more than 4.9 mg O₂ L⁻¹. **B)** Mean longest continuous spell of mild hypoxia per grid cell, averaged across 1993–2024. Values represent the mean number of consecutive days per year during which bottom-water oxygen remained below 4.9 mg O₂ L⁻¹.

## 4 Discussion

Decreasing fish biomass has both ecological and economic consequences. Management actions to mitigate this and to enhance recovery potential have a greater chance of success if they are based on a good understanding of the primary drivers of biomass decline. Deoxygenation occurs naturally in many marine systems but has increased in both extent and frequency in recent decades and is an urgent issue around the globe (1, 4, 6). Most studies have focused on thresholds of oxygen critical for organisms to sustain life, whereas very limited knowledge exists on how and to what extent more ecologically relevant mild decreases in aquatic oxygen level may affect wild fish in sub-lethal ways. We carried out experiments to investigate whether a prolonged decrease in oxygen to ∼4.9 mg O_2_ L^-1^ that matches persistent mild hypoxic conditions around Denmark including the Western Baltic Sea (**Figures 3; 4**), would result in reduced growth and/or affect other physiological performance traits of Atlantic cod. We found that despite plentiful access to food, oxygen levels well above what is normally referred to as critical levels for sustaining life had profound negative effects on growth and general nutritional health of cod, as well as on metabolic capacity. Mildly hypoxic conditions have persisted in Danish coastal waters for periods of up to 100 days in some areas and have increased in frequency.

### Energy intake, gastric evacuation and growth

Appetite in fish is closely linked to gastric evacuation; as food is digested, it leaves the stomach, signaling a return of appetite, as the stomach’s fullness decreases. Homeostatic control of appetite is regulated by the hypothalamus. Peripheral nutrients and hormones travel via the blood from the gastrointestinal tract to this center and facilitate the release of central feeding regulators. However, most studies on appetite used domesticated fish bred in captivity for generations under optimal abiotic conditions, and little is known about how reduced oxygen levels affect gastric evacuation and appetite in wild fish that are exposed to suboptimal conditions (47, 48).

Compared to cod in well-oxygenated waters, cod subjected to mild hypoxia had reduced energy intake after a few days, decrea<u>s</u>ing their energy intake over time. This difference is most likely explained by a slower evacuation rate. More specifically, the iterated evacuation rates of cod in mild hypoxia were reduced by approximately 40% compared to those observed under normoxic conditions. In addition, moderate hypoxia appears to affect not only gastric evacuation but also stomach filling, resulting in a potentially important, combined effect on overall stomach content dynamics. The only comparable previous study of the effect of reduced oxygen levels used cod acutely exposed to low oxygen conditions and fed a single meal, resulting in a 20-30% reduction in gastric evacuation rate(49). The small difference between this estimate and ours may have arisen due to combined effects of sustained feeding loads and elevated temperatures in our study. Alternatively, slight genetic differences in hypoxia tolerance may have arisen due to differences in oxygen prevalence in the local environment oxygen (28, 50, 51). The study by Chabot from 2015 used Atlantic cod from Canada, while Baltic cod has been isolated from other Atlantic cod populations for 7000 to 8000 years, likely leading to pronounced region-specific adaptations (15).

The reduced gastric evacuation rate and stomach filling observed in our cod exposed to mild hypoxia resulted in reductions in growth rate, condition, and hepatosomatic index (HSI) by 33%, 10%, and 30%, respectively, over the six-week experiment compared to individuals exposed to normoxic conditions. Cod is a lean fish, storing most of its lipid reserves in the liver (52–54). These reserves are crucial to support energy-demanding processes during periods when food is scarce (55, 56). Consequently, compromised liver growth in periods of high food abundance but limited oxygen, as reflected by the present 30% decrease in HSI, will have significant fitness consequences for cod in their natural environment. Since weight and condition of spawners have a positive effect on cod recruitment, the ongoing decline in aquatic oxygen conditions may be detrimental for recovery (57).

### Aerobic performance and oxygen carrying capacity

We found that long-term exposure to mild hypoxia significantly reduced MMR, indicating a diminished capacity to support energetically demanding activities under chronically oxygen-limited conditions. In contrast, MinṀO₂ did not differ between treatments, showing that hypoxia-exposed fish could maintain basal metabolic demands. The maintenance of MinṀO₂, coupled with the reduction in MMR, resulted in a significantly lower AS in hypoxia-acclimated cod. AS represents the metabolic capacity available for activities beyond basic maintenance, including growth, locomotion, foraging, and reproduction, which are therefore constrained (58, 59).

Reductions in AS due to decrease in MMR under hypoxic conditions have previously been reported for cod, thus supporting our observations (60, 61). Lower AS may explain the observed reduced gastric evacuation rate in mild hypoxia. Feeding is followed by a distinct increase in the oxygen uptake, a phenomenon known as specific dynamic action (SDA) (62). This represents the energy required for the digestion and absorption of food and, in particular, the transformation, absorption and deposition of nutrients into body tissues (63). Prolonged mild hypoxia may prolong the postprandial condition and suppress SDA, due to reduced aerobic scope lowering the oxygen available for digestive processing and prolonging digestion time (41). Factors that compromise the increased postprandial blood supply (and hence oxygen delivery) to the gastrointestinal tract are likely to slow digestion or hamper processing efficiency. Although not tested for fish feeding in mild hypoxia, acute exposure to severe hypoxia has been shown to decrease the absolute blood flow to the gastrointestinal tract thus compromising digestion (24, 64).

In an attempt to maintain homeostasis, fish in mild hypoxia acclimated by increasing hemoglobin and hematocrit concentrations, enhancing oxygen carrying capacity. The significantly reduced size of the spleen in cod in mild hypoxia indicates an ongoing production and mobilization of erythrocytes from this organ and into the bloodstream, shifting away from its normal red blood cell storage function (65–67). Although these hematological adjustments partially mitigated the negative effects of prolonged exposure to mild hypoxia, it was clearly insufficient to maintain AS at normoxic levels. This reduction in available aerobic energy could constrain activity, with ecological implications such as reduced predator escape, altered foraging capacity and success, and/or increased vulnerability to trawling. Activity levels under chronic mild hypoxia should be estimated in future studies, to explore potential additional consequences for fitness and survival.

### Spread of mild hypoxia in Danish coastal waters

We show that the extent of mild hypoxia in inner Danish waters has increased from 2016 onwards. The increase is consistent with previous studies documenting deterioration of oxygen conditions in the region and an expansion of hypoxia in response to eutrophication and climate-driven changes in stratification and water temperature (6, 9–11, 27, 46, 68). Further work would be needed to observe and model the effects of spreading mild hypoxia on distribution, growth and mortality of cod. For example, moving up in the water column where oxygen levels are better may leave the fish at a greater risk of predation from e.g. cormorants and seals (26). In addition, although mild hypoxia in our controlled experiments was non-lethal and elicited physiological adaptations, the combined effects of multiple stressors in a natural environment would likely further reduce the capacity of fish to cope with prolonged oxygen depletion, leading to impaired fitness, reduced survival, and ultimately population-level consequences.

In conclusion, we provide strong evidence that even subtle reductions in oxygen availability (mild hypoxia) impose significant limitations on the physiological performance of cod, including severely reduced growth and aerobic capacity. The effects of hypoxia cannot be understood and estimated simply by separating marine environments into hypoxic and non-hypoxic areas and assuming that conditions in the latter are benign. Such binary classifications risk obscuring the ecological consequences of more subtle oxygen reductions that can still impose significant physiological and behavioral constraints. Marine ecosystems may experience the consequences of mild hypoxia long before they develop conventionally defined hypoxic zones. Incorporating these insights into management will be essential to improve conservation of fish assemblies in both open ocean and coastal systems, including predictions of the effects of subtle—not only severe—deoxygenation at spatial, temporal, and ecological scales most relevant to the ecosystem.

## ACKNOWLEDGEMENTS

The project is co-funded by the European Union through the European Maritime, Fisheries and Aquaculture Programme (EMFAF), under the project Growth and natural mortality in cod; effects of seals, oxygen depletion and food quality, and implications for sustainable management (MERTOR).

