## Supplementary materials for "Mild hypoxia profoundly affects marine fish growth and performance, highlighting underestimated impacts of ocean deoxygenation"

#### for

#### Morphometric data

**Table S1.** Basic data (mean ± s.d.) from the start and end of the growth experiments at normoxia (Nor) and moderate hypoxia (Mod) treatment, respectively

| | Start | | | End | | | |
|---|---|---|---|---|---|---|---|
| Treatment / Basin no. | $W$ (g) | $L$ (cm) | $K$ | $W$ (g) | $L$ (cm) | $K$ | $n$ (†) |
| Nor 1 | $185 \pm 52^{a}$ | $28.3 \pm 2.4^{a}$ | $0.80 \pm 0.06^{a}$ | $418 \pm 108^{a}$ | $33.0 \pm 2.8^{a}$ | $1.14 \pm 0.06^{a}$ | 18 (3) |
| Nor 2 | $180 \pm 43^{a}$ | $27.8 \pm 1.7^{a}$ | $0.81 \pm 0.10^{a}$ | $388 \pm 86^{ab}$ | $32.4 \pm 2.0^{a}$ | $1.13 \pm 0.12^{a}$ | 18 (1) |
| Nor 3 | $203 \pm 50^{a}$ | $29.0 \pm 2.0^{a}$ | $0.83 \pm 0.15^{a}$ | $402 \pm 107^{ab}$ | $32.8 \pm 2.8^{a}$ | $1.12 \pm 0.15^{a}$ | 18 (2) |
| **Mean** | **188 ± 48** | **28.3 ± 2.0** | **0.81 ± 0.11** | $\mathbf{402 \pm 99^{*}}$ | **32.7 ± 2.5** | $\mathbf{1.13 \pm 0.11^{*}}$ | |
| Mod 1 | $198 \pm 50^{a}$ | $28.8 \pm 2.1^{a}$ | $0.81 \pm 0.07^{a}$ | $336 \pm 63^{ab}$ | $32.1 \pm 2.1^{a}$ | $1.01 \pm 0.08^{b}$ | 18 (3) |
| Mod 2 | $200 \pm 59^{a}$ | $29.0 \pm 2.2^{a}$ | $0.80 \pm 0.10^{a}$ | $338 \pm 81^{ab}$ | $32.1 \pm 2.2^{a}$ | $1.01 \pm 0.09^{b}$ | 18 (2) |
| Mod 3 | $186 \pm 50^{a}$ | $28.3 \pm 2.2^{a}$ | $0.80 \pm 0.07^{a}$ | $313 \pm 82^{b}$ | $31.3 \pm 2.6^{a}$ | $1.00 \pm 0.11^{b}$ | 18 (1) |
| **Mean** | **196 ± 52** | **28.8 ± 2.2** | **0.80 ± 0.08** | $\mathbf{329 \pm 76^{*}}$ | **31.8 ± 2.3** | $\mathbf{1.00 \pm 0.09^{*}}$ | |

† Number of fish that died during the experiment

[a,b]Different superscript letters within the same column denote statistically significant differences among basins ($p < 0.05$)

* Statistically significant differences between the mean values for the two treatments ($p < 0.05$).

#### Feeding and energy intake

The per capita mean sustained maximum feeding rate of well-fed fish $C_{\mathrm{max}}$ (kJ $d^{-1}$) for each tank was calculated using (Jobling, 1988):

$$C_{\mathrm{max}} = 0.223e^{0.104T-0.000112T^3}W^{0.802} \qquad (\mathrm{kJ\ d^{-1}}), \tag{1}$$

where $T$ (°C) is temperature and $W$ (g) is body mass.

$C_{\mathrm{max}}$ was used to determine the amount of food allotted to the fish during the first two days to avoid initial overloading of the digestive system. On day 1 of the experiment, the feeding level $f$ was 25% of $C_{\mathrm{max}}$ and increased to 50% on day 2:

$$F = NE_{\mathrm{F}}^{-1}0.001fC_{\mathrm{max}} \qquad (\mathrm{kg\ d^{-1}}), \tag{2}$$

where $F$ is the amount of food provided and eaten, $N$ is the number of fish in the respective tanks and $E_{\mathrm{F}}$ is the energy density of the feed (MJ $kg^{-1}$). The fish were fed to satiation from day 3 onwards.

#### Gastric evacuation rate and stomach filling

We examined the effects of mild hypoxia on gastric evacuation rate as well as on stomach content mass (stomach filling) each day after feeding. These two response variables are interrelated because the current stomach content is a result of the balance between feeding and evacuation rates. So, they cannot be estimated directly from feeding data.

We recovered and weighed the stomach contents of the euthanized cod not used in the respirometry trials 24 hours after the last feeding (**Table 2**). The stomach content mass immediately after the last feeding was then estimated using a gastric evacuation model to hindcast the content from time of recovery to immediately after last feeding (Andersen et al., 2021):

$$\sqrt{S_t} = \sqrt{S_n} - \frac{1}{2}\rho t \quad (\sqrt{\mathrm{g}}) \tag{3}$$

where $S_n$ and $S_t$ are the stomach content mass (g) immediately after the last feeding of the fish and at recovery of the content, respectively, $t$ is the time interval (h), and $\rho$ the evacuation rate parameter. The stomach content mass after the last feeding was thus estimated as:

$$S_n = \left(\sqrt{S_t} + \frac{1}{2}\rho t\right)^2 \quad (\mathrm{g}) \tag{4}$$

Also, the contents $S_i$ ($i = 1, 2, \ldots, n$) on all days immediately after feeding were estimated as a result of the food mass remaining from the preceding day plus the consumption of the new meal (with an inter-feeding interval of 24 h) using the daily feeding rate $F_i$ (g) and the evacuation model:

$$S_i = \left(\sqrt{S_{i-1}} - \frac{1}{2}\rho 24\right)^2 + F_i \quad (\mathrm{g}) \tag{5}$$

Here, the value of $S_n$ emerges on the day of final feeding after successive calculations of $S_i$ each day from start to end of the growth experiment.

The challenge is to estimate the value of $\rho$ in a first step. This was done iteratively by the Goal Seek feature in the software Microsoft Excel (Microsoft Corp.) to find the value of $\rho$ that provides identical values of $S_n$ as estimated from Equations (4) and (5).

In the process, $\rho$ was expanded as a function of the variables cod length $L$ (cm), temperature $T$ (°C) and prey energy density $E$ (kJ $g^{-1}$) using the parameter values provided by Andersen (2012) to estimate the feed-specific basic rate parameter $\rho_0$ from

$$\rho = \rho_0 L^{1.30} e^{0.083T} E^{-0.85} \quad \left(\sqrt{\mathrm{g}}\,\mathrm{h}^{-1}\right) \tag{6}$$

This allowed us to include the cod length increase (by linear interpolation) during the growth experiment in the iterative process as well as to compare directly the estimates of the basic evacuation rate parameter $\rho_0$ obtained from the two treatments.

The iterative process was executed on a group basis for each of the three replicates (basins) in the two treatments, because we have data exclusively on the total daily feeding rate $F_i$ (g) by basin.

The estimates of the basic gastric evacuation rate parameter ($\rho_0$) and stomach filling immediately after last feeding ($S_n$) are shown by basin in **Table S2**, whereas the trends of stomach filling $S_i$ over time of the experiment for the two treatments are displayed in **Figure S1**.

**Table S2.** Calculated data (mean ± s.d.) from termination of the growth experiments at normoxia (Nor) and moderate hypoxia (Mod) that are used together with daily feeding rates in equations to estimate the daily stomach filling as well as the basic evacuation rate parameter $\rho_0$ for the two oxygen regimes.

| Treatment / Basin no. | $L$ (cm) | $t$ (h) | $S_t$ (g) | †$S_n$ (g) | †$\rho_0$ $\times 10^{-3}$ | $n$ obs. |
|---|---|---|---|---|---|---|
| Nor 1 | 32.4 ± 1.9 | 20.1 ± 0.8 | 4.46 ± 2.51 | 21.6 | 4.61 | 10 |
| Nor 2 | 32.4 ± 1.5 | 23.5 ± 0.7 | 5.35 ± 5.38 | 22.7 | 3.81 | 12 |
| Nor 3 | 32.8 ± 2.1 | 25.9 ± 0.9 | 1.89 ± 1.62 | 18.6 | 4.07 | 9 |
| Mod 1 | 31.9 ± 1.5 | 21.3 ± 0.6 | 3.38 ± 3.59 | 10.4 | 2.42 | 10 |
| Mod 2 | 31.7 ± 1.6 | 23.6 ± 0.9 | 1.35 ± 1.84 | 7.86 | 2.60 | 11 |
| Mod 3 | 31.1 ± 2.4 | 26.5 ± 0.7 | 1.89 ± 1.87 | 8.83 | 2.32 | 10 |

†Only the group values are available for the daily feeding rates (communal feeding in each basin). The estimates of $S_n$ and $\rho_0$ are therefore group estimates without s.d.

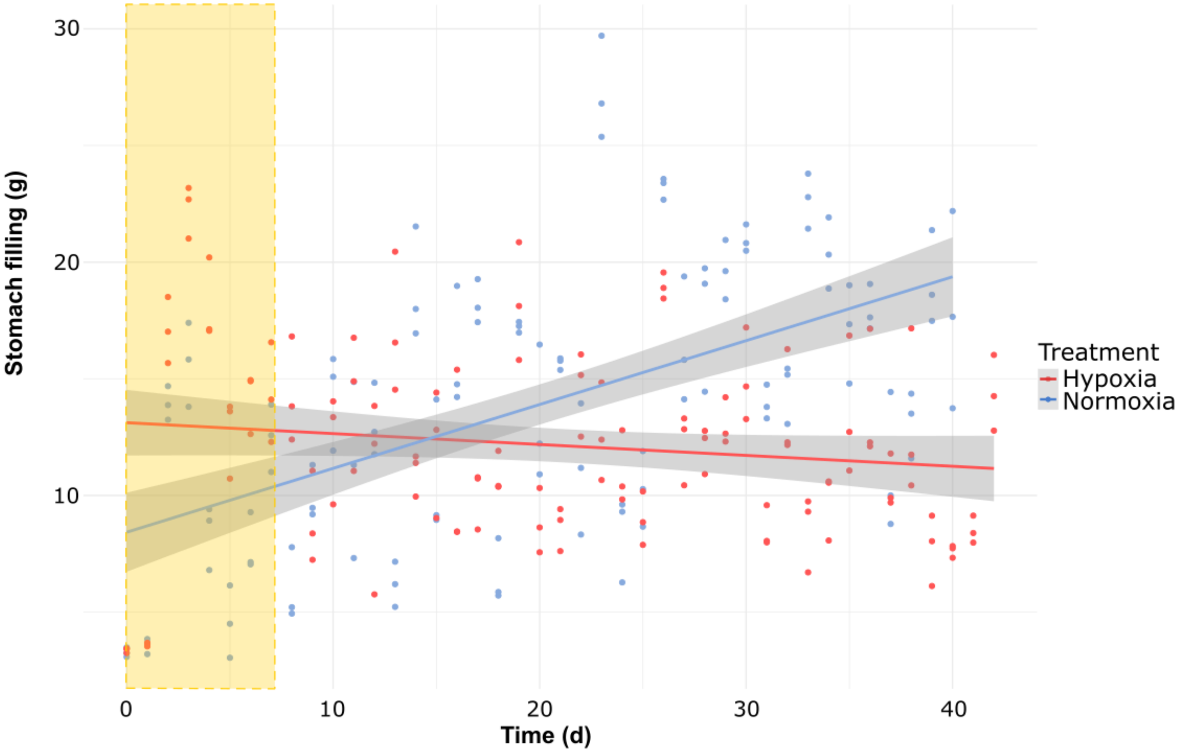


**Figure S1.** Average relationship between daily stomach filling (g) and time (days) across the two treatments (mild hypoxia and normoxia). Individual data points are shown for each treatment group, along with linear regression trendlines and their 95% CI (shaded areas). Yellow shaded area shows the time of gradual oxygen decrease to the mild hypoxia level over 7 days.

### Supplementary analysis of Baltic Sea bottom-water hypoxia

This part presents supporting analyses of mild bottom-water hypoxia across five ICES sub-areas in the Baltic Sea, based on the Copernicus Marine Service reanalysis product (cmems_mod_bal_bgc_my_P1D-m, 1993–2024).

#### Spatial extent: daily hypoxic fraction

The daily hypoxic fraction was defined as the percentage of ocean grid cells within the five-area domain in which bottom-water oxygen (o2b) fell below the mild hypoxia threshold of 4.9 mg $O_2$ $L^{-1}$ (~153 mmol $m^{-3}$) on a given day. Grid cells were identified as ocean based on data availability in the first time step of each annual file; the fraction is unweighted, treating each grid cell equally regardless of its area. This metric provides a daily measure of the spatial extent of mild hypoxia across the study domain. The daily series shows substantial seasonal and interannual variation, but the smoothed curve suggests that mild hypoxia affected a larger fraction of the domain in the later part of the record than in much of the earlier period (**Figure S2**)

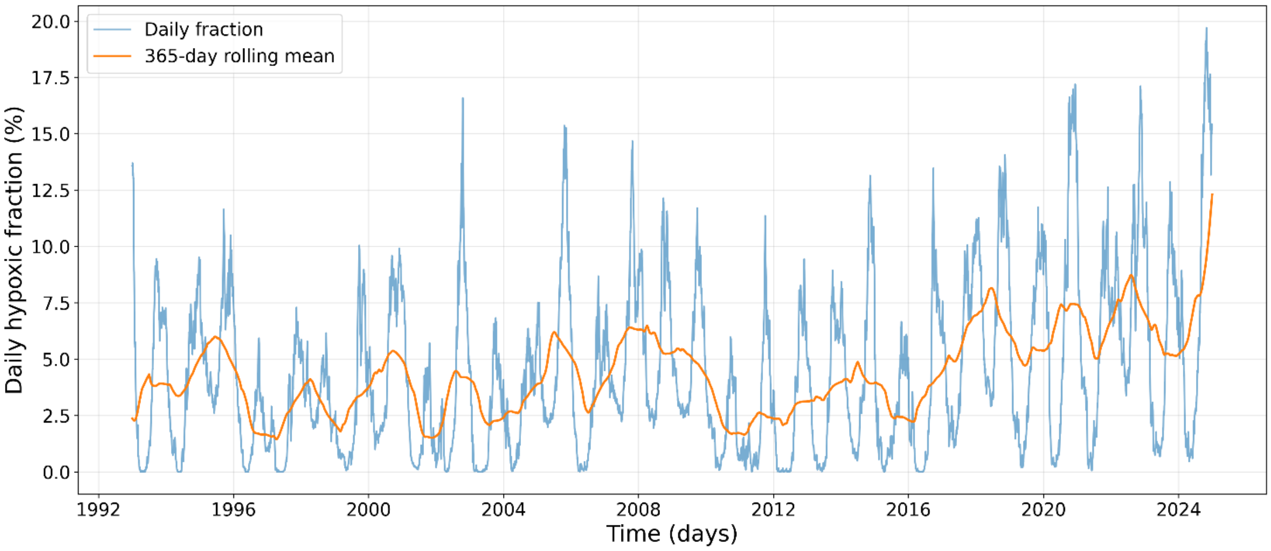


**Figure S2**. Daily fraction of the area affected by mild hypoxia from 1993 to 2024, calculated as the percentage of grid cells with bottom-water oxygen concentrations below 4.9 mg $O_2$ $L^{-1}$. The blue line shows the daily values, and the yellow line shows the 365-day centered rolling mean.

#### Spatial extent: annual integrated hypoxic burden

To quantify the cumulative annual expression of mild hypoxia, the daily fraction was integrated over each calendar year using the trapezoidal method, yielding an annual hypoxic burden. This area-under-the-curve (AUC) metric combines the magnitude and duration of mild hypoxia within a given year and therefore provides an integrated measure of annual hypoxic burden. Although the series exhibits some interannual variability, the later part of the record is generally characterized by higher values than the earlier years, indicating that mild hypoxia occupied a larger fraction of the domain and/or persisted for longer within individual years (**Figure S3**). Together with the daily fraction time series, this metric supports the interpretation that the spatial extent and cumulative burden of mild hypoxia have increased from 2017 and onwards.

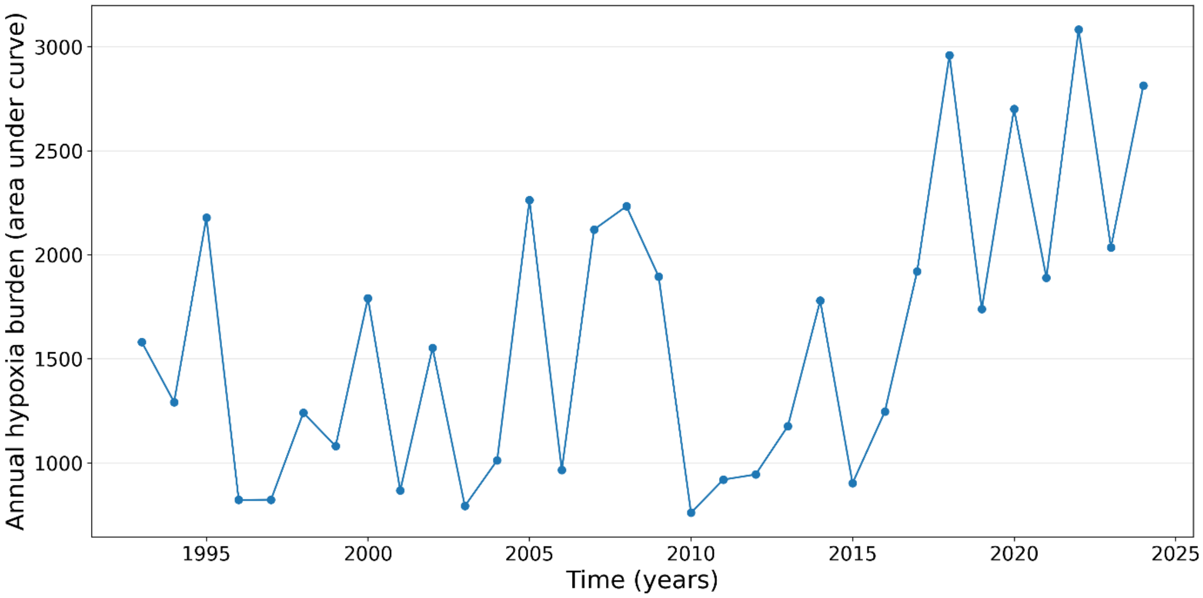


**Figure S3**. Annual integrated hypoxic burden from 1993 to 2024, expressed as area under the curve (AUC) of the daily hypoxic fraction time series. Higher values indicate years with a greater cumulative spatial extent and/or duration of mild hypoxia.

#### Temporal persistence: spatial change in the longest hypoxic spell

The difference in the mean longest continuous mild hypoxic spell per year between the late period (2017–2024) and the early period (1993–2016) was calculated for each grid cell by first estimating, for each year, the maximum number of consecutive days with bottom-water oxygen below 4.9 mg $O_2$ $L^{-1}$, and then averaging these annual values within each period. The mapped difference was subsequently obtained as the period mean for 2017–2024 minus the corresponding mean for 1993–2016. This comparison reveals a spatially heterogeneous response, with several areas showing longer uninterrupted periods of mild hypoxia in the late period, in some cases by up to approximately two months, consistent with an increase in the temporal persistence of mild hypoxia in parts of the study domain (**Figure S4**).

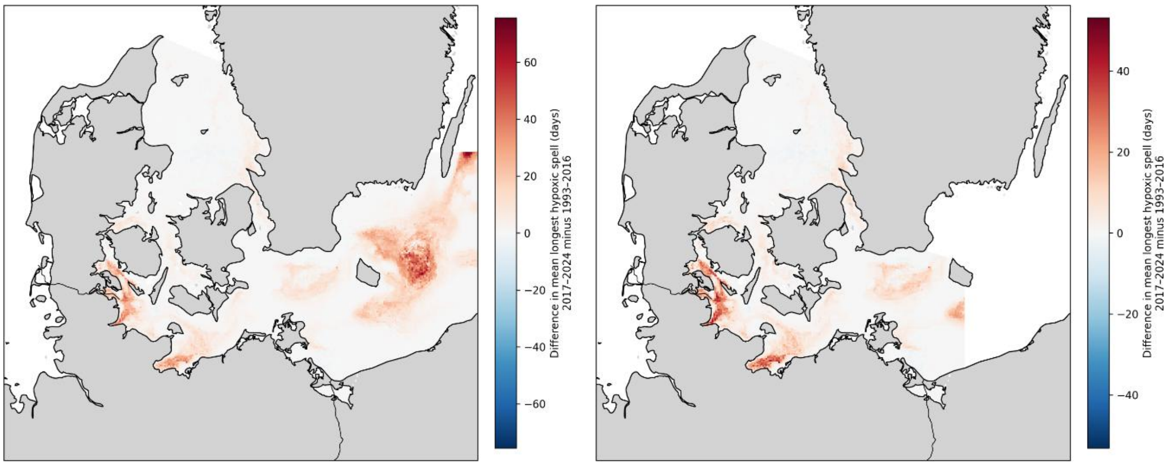


**Figure S4**. Difference in the mean longest continuous annual spell of mild hypoxia between 2017–2024 and 1993–2016 across the study area. Values were calculated for each grid cell as the mean number of consecutive hypoxic days in 2017–2024 minus the mean number of consecutive hypoxic days in 1993–2016.
